# Combination treatment with AZD-8055 and celastrol extends lifespan in genetically diverse female UM-HET3 mice

**DOI:** 10.64898/2026.11.30.770234

**Authors:** Wayne Mitchell, Alexander Tyshkovskiy, Anastasia V. Shindyapina, Richard A. Miller, Vadim N. Gladyshev

## Abstract

Interventions to be tested for potential effects on lifespan are traditionally selected on a case-by-case basis using a mixture of *ad hoc* criteria. Across known lifespan-extending interventions and mammalian species, there are conserved changes in gene expression associated with increases in mammalian longevity. Therefore, we sought to utilize these conserved changes in gene expression positively associated with longevity in mammals, termed longevity signatures, to screen for drugs with potential effects on mouse lifespan. We generated a hepatic and renal RNA-seq dataset of 45 candidate interventions, selected from *in silico* screens and from *in vitro* screens, in which interventions were administered to genetically diverse UM-HET3 mice for 1 month in their diets. Based on the mRNA changes, we selected 9 compounds or combinations and tested their effects on lifespan in UM-HET3 mice following the protocol of the Interventions Testing Program (ITP). A combination of AZD-8055 and celastrol extended median lifespan in female UM-HET3 mice and the 90^th^ percentile age by 10.7% and 10.5%, respectively, although interpretation was complicated by the generally shorter lifespans of the control females, which was 70 days below the average for female ITP cohorts. Additionally, ML-228, selumetinib + celastrol, and RO4987655 all increased the 90^th^ percentile age in females, compared to control females. No treatments significantly affected the lifespan of males. These results shed light on the ways in which mRNA-based signatures can contribute to the discovery of new drugs and combinations that extend lifespan.

## INTRODUCTION

The Interventions Testing Program (ITP) has been highly influential in identifying drugs that affect lifespan in genetically diverse mice^1–3^. However, the selection of candidate interventions to be tested by the ITP is case-by-case, often requires preliminary data, and is sometimes based on preclinical data that may or may not be relevant to a potential effect on the lifespan of wild-type mice (e.g. effects on lifespan in simpler model organisms, effects on lifespan in mouse disease models, effects on the accumulation of senescent cells, etc.). Given that few known interventions significantly extend the lifespan of male mice (https://www.nia.nih.gov/research/dab/interventions-testing-program-itp/supported-interventions), and even fewer extend the lifespan of female mice^4–7^, the discovery of new lifespan-extending drugs could lead to significant progress in improving health outcomes. As of January 2026, the ITP has completed 100 full survival studies. Of these, 11 agents led to significantly increased survival only in males, 1 led to a significant increase only in females, and 3 led to significant benefits in both sexes. It would be particularly helpful to develop a complementary high-throughput methodology that can screen thousands of pharmacological compounds and identify candidates that extend the lifespan of genetically diverse mice based solely on molecular data.

We recently reported the use of longevity gene expression biomarkers^8,9^, termed ‘longevity signatures’, to perform *in silico* and *in vitro* screening and identify top-ranking pharmacological compounds predicted to extend mouse lifespan^10^. In that study, following measurement of gene expression changes induced in 4-month-old male UM-HET3 mouse livers and kidneys after 1 month of treatment with 25 top-ranking interventions, 10 interventions were selected for lifespan studies in aged C57BL/6JN mice. Out of the ten, four compounds (selumetinib, AZD-8055, LY294002, KU-0063794) significantly increased lifespan in males, whereas one of the ten compounds (celastrol) significantly increased lifespan when both sexes were combined. These promising results suggest that selecting candidate drugs based on RNA signatures may be effective at identifying lifespan-extending interventions.

In this study, we have expanded to 45 the number of interventions screened for their effects on gene expression in 3-month-old male UM-HET3 mouse livers and kidneys. Based on aggregate association with longevity signatures, we selected 9 interventions or combinations (ascorbyl palmitate, enzastaurin, KU-0063794, celastrol, selumetinib + celastrol, AZD-8055 + celastrol, ML-228, rilmenidine, and RO4987655) for lifespan studies in UM-HET3 mice according to the ITP protocol^2^, albeit at a single test site. We found that a combined dietary treatment of AZD-8055 and celastrol extended the median lifespan of female UM-HET3 mice, and also yielded a significant increase in our measure of extreme longevity, the 90^th^ percentile Wang-Allison test^11^. Interpretation of this finding is somewhat compromised by the unusually short lifespan of females in the present study, which was 70 days shorter than expected based on prior ITP data on untreated females. No other intervention demonstrated significant effects on median lifespan in male or female mice. This study identifies an additional candidate geroprotective combination with the potential to extend mouse lifespan, discovered in an unbiased manner based solely on molecular data.

## MATERIALS AND METHODS

### Materials, diets, and animals

Selumetinib, ascorbyl palmitate, rilmenidine phosphate, KU-0063794, celastrol, and enzastaurin were purchased from Adooq Bioscience LLC (Irvine, CA). ML-228, AZD-8055, and RO4987655 were purchased from MedChemExpress (Monmouth Junction, NJ). All compounds were guaranteed a purity >98%. Reagents for the isolation of total RNA were acquired from Revvity (Waltham, MA). All diets (compound-containing and control) were purchased from TestDiet® (Richmond, IN) as ground and re-pelleted Purina 5LG6 formulations. Following receipt of each batch of diets, they were stored at 4°C and used within 6 months after compounding. All other solvents and chemical reagents, unless specifically mentioned, were purchased from Sigma-Aldrich (St. Louis, MO).

UM-HET3 mice were bred in the Miller colony (University of Michigan) for the short-term treatment and for the lifespan studies. Males were weaned at 3 mice per cage, and females at 4 mice per cage. Mice received Purina 5LG6 diet until 6 months of age, at which point the compound-containing diets were administered for the rest of their lifespans. Treatment groups were randomized and assigned on a per cage basis. Food and water were available *ad lib*. Mice were maintained on acidified water (pH adjusted to 2.7 by addition of HCl) in a specific pathogen-free facility on a 12:12 hour light:dark cycle throughout the duration of the experiments. Mice that died were not replaced, so the number of mice per cage declined after each death. Mice found to be moribund, i.e. so ill that they were deemed unlikely to survive another 48 hours, were euthanized for humane reasons, and the date of euthanasia was recorded as the closest estimate for age at death. A mouse was declared to be moribund if it showed more than one of the following clinical indications: i) abnormal gait, ii) rapid weight loss, iii) an ulcerated or bleeding tumor, iv) severe lethargy/reluctance to move following gentle prodding, and v) inability to eat and/or drink. The colony was evaluated for viral titers and parasites using a sentinel system every three months, and all such tests were negative throughout the period of study. Mice were removed from the study due to fighting according to the criteria used in previous ITP studies. All removed mice were treated as alive at the date of their removal and were declared lost to follow-up thereafter. Thus, they were excluded from determination of median and 90^th^ percentile lifespan, but included in the log-rank test procedure for survival. All animal protocols were reviewed and approved by the University of Michigan Institutional Animal Care and Use Committee (IACUC).

### Measurement of drug concentration in diets

A subset of pellets from each diet treatment was stored at -20°C. On the day of LC-MS analysis, three pellets for compound-containing diets and one pellet for control diets were pulverized into a dry powder. Then, dry powder was weighed and added to 2 ml tubes pre-filled with 2.8 mm ceramic beads, after which methanol was added to bring each sample to a final concentration of 20 mg/ml. After this, samples were homogenized at 5 m/s for 1 minute using a Bead Ruptor Elite (OMNI International, Kennesaw, GA). Samples were spun at 13,000xg for 5 minutes (23°C), and 400 µL of each supernatant was added to 600 µL water. The resulting dilutions were loaded into SureSTART MSCERT+ autosampler tubes (ThermoFisher, Waltham, MA). For quantitative analysis, standard curves were prepared in duplicate by spiking diluted supernatant from homogenized control diet with 0, 10, 50, 100, 500, 1000, 5,000, and 10,000 ng/ml interventions, and standards were run on the same day as the diets containing interventions. Since AZD-8055 and KU-0063794 have the same exact mass, the compounds were split into two sets and standard curves were generated for both. Peak area response for each sample was compared against a non-linear regression of the standards, and drug concentrations in diets were expressed as ppm (mg intervention per kg food).

Samples were analyzed on a UHPLC-qTOF (Agilent Technologies, Santa Clara, CA) using a binary mixture of 99.9% ultrapure water / 0.1% formic acid (solvent A) and 99.9% acetonitrile / 0.1% formic acid (solvent B). The column used was a Kinetex® 1.7 µm EVO C18 (Phenomenex, Torrance, CA), which was maintained at 45°C during the chromatographic runs. The flow rate was set to 0.5 ml/min. Following autosampler injection of 5 µl of sample, compounds were eluted using the following gradient: 0-0.2 min, 95% solvent A; 0.2-5.2 min, 95% to 2% solvent A; 5.2-6.3 min, 2% solvent A; 6.3-8 min, 95% solvent A.

### mRNA-seq

Approximately 10 mg of frozen liver and kidney tissue from each animal was homogenized in 2 ml tubes pre-filled with 2.8 mm ceramic beads for 30 seconds at 4 m/s on a Bead Ruptor Elite (OMNI International, Kennesaw, GA) homogenizer. After clearing of insoluble material by centrifugation at 13,000xg for 5 minutes at 4°C, the supernatants were loaded into 96-deep well plates and total RNA was purified using a chemagic™ 360 (Revvity, Waltham, MA) following the manufacturer’s protocol. RNA concentration was measured by Qubit (ThermoFisher Scientific, Waltham, MA), and mRNA-seq libraries were prepared with TruSeq Stranded mRNA LT Sample Prep Kit according to TruSeq Stranded mRNA Sample Preparation Guide, Part # 15031047 Rev. E. Libraries were quantified using the Bioanalyzer (Agilent Technologies, Santa Clara, CA) and sequenced with Illumina NovaSeq6000 S4 or NovaSeq X Plus (2×150 bp) (reads trimmed to 2×100 bp) to obtain read depth of 20 million reads per sample. The BCL (binary base calls) files were converted into Fastq using the Illumina package bcl2fastq. Fastq files were mapped to the *mm39* (GRCm39) mouse genome using STAR v2.7.11b^12^, and raw gene counts were obtained using featureCounts^13^.

### Association with longevity signatures after 1 month of treatment in young mice

RNA-seq data from liver and kidney samples were generated in five rounds. Raw expression data were filtered separately for each round and tissue, and genes with at least 5 reads in at least 50% of samples were retained for downstream analysis. Gene annotations were mapped to Entrez IDs, and expression profiles were normalized using RLE normalization. Differential expression analysis for each compound and tissue was performed using edgeR^14^. To estimate the pooled effect of each compound across tissues, data from both tissues were analyzed jointly, with tissue included as a covariate in the statistical model. Multiple testing was controlled using the Benjamini–Hochberg (BH) method, and genes with a BH-adjusted p-value < 0.05 were considered significant.

To assess the association of transcriptional changes induced by 1 month of compound treatment in young male UM-HET3 mice with longevity biomarkers, we performed GSEA-based testing of compound-induced gene expression changes for two classes of reference signatures: (i) signatures of established lifespan-extending interventions, including GH deficiency, caloric restriction, rapamycin, and transcriptomic signatures associated with median and maximum lifespan extension^9^; and (ii) signatures observed in naturally long-lived mammalian species across tissues^8^. Genes were ranked by signed statistical strength, calculated as −log_10_(p-value) × sign(logFC).

### Pathway activity analysis of liver transcriptomic changes in 22-month-old mice

Liver gene expression data from male and female UM-HET3 mice assigned to nine dietary treatment groups, together with age- and sex-matched controls, were filtered to retain genes with at least 10 reads in at least 20% of samples. Expression data were normalized using the RLE method and log-transformed. Pathway activity was quantified at the individual sample level using gene set variation analysis (GSVA)^15^. Hallmark, Kyoto Encyclopedia of Genes and Genomes (KEGG), and Reactome gene sets were obtained from MSigDB^16,17^ using the msigdbr R package and mapped to mouse Entrez gene identifiers. GSVA scores were calculated separately within each sex using a Gaussian kernel, yielding one activity score for each pathway and sample.

Pathways exhibiting differential activity among treatment groups were identified separately in males and females. For each pathway, all treatment groups were modeled using a single linear model, and treatment-versus-control contrasts were specified for all non-control groups. A moderated F-test implemented in limma^18^ was used to test whether pathway activity was altered by at least one treatment. The resulting p-values were adjusted across all tested pathways using the BH procedure, and pathways with an adjusted p-value < 0.05 were retained for treatment-specific characterization.

For each pathway meeting this criterion, every treatment group was compared with the corresponding control group, and the resulting p-values were adjusted using Dunnett’s procedure to account for multiple comparisons with a shared control. Treatment-minus-control differences in GSVA scores were visualized for representative pathways. Pathways were ordered by hierarchical clustering of their treatment-effect profiles using Manhattan distance and average linkage.

### Association of liver transcriptomic changes with longevity signatures in 22-month-old mice

Associations between treatment-induced transcriptional changes and longevity-related gene expression signatures in 22-month-old UM-HET3 mice were evaluated at the individual sample level. Within each sex, log-transformed, RLE-normalized expression values for each gene were standardized using the mean and standard deviation estimated from the corresponding sex-matched control group.

Genes significantly associated with each longevity signature (BH-adjusted p-value < 0.05) were retained. Directional gene weights were calculated as the signature-derived effect size (slope or logFC) divided by its standard error. Absolute weights were truncated at 10 to limit the influence of genes with extreme statistics and were subsequently normalized so that the sum of their absolute values was equal to 1. For each sample, a longevity signature score was calculated as the weighted sum of the standardized expression values across all retained genes. The resulting scores were then centered and scaled using the mean and standard deviation of the corresponding sex-matched control group scores. Positive scores therefore indicate greater concordance with the longevity-associated signature relative to controls, whereas negative scores indicate an opposing transcriptional pattern.

For each signature and sex, all treatment groups were analyzed using a single linear model with treatment as the explanatory variable. Estimated marginal means and standard errors were obtained for each group, and the resulting p-values were adjusted using Dunnett’s procedure. Estimated marginal means were visualized using heatmaps.

Analysis of signature matching between short- and long-term treatments in males was performed for the 9 interventions selected for the longevity study. Pairwise Spearman correlations were calculated between short- and long-term differential expression signatures, and candidate interventions were ranked by decreasing correlation. The proportion of interventions whose corresponding signatures appeared among the top-ranked candidates was calculated in both directions and visualized with cumulative matching characteristic curves. Retrieval AUC was calculated as (*N* − *r*)/(*N* − 1), where *N* is the number of interventions and *r* is the rank of the corresponding signature. Statistical significance of the mean retrieval AUC across interventions was assessed with a two-sided permutation test using 10,000 random permutations of intervention labels.

### Statistical analyses

P-values for assessment of effects on lifespan were determined by log-rank and Wang-Allison tests^11,19^. Statistical tests were performed using STATA (StataCorp, College Station, TX). Sample sizes (n) for lifespan experiments are summarized in **Table 1**.

**Table 1.** Summary statistics of lifespan results. Lifespan experiments statistics

| Compound(s) | Dosage(s) (ppm) | n (Males, Females) | Median Lifespan in Days (Males, Females) | 90th Percentile Age in Days (Males, Females) | Log-rank P-value (Males, Females) | Wang-Allison P-value (Males, Females) |
|---|---|---|---|---|---|---|
| AZD-8055, Celastrol | 20, 8 | 63, 56 | 829, 900 | 1161, 1118 | 0.57, 0.019 | 0.78, 0.0013 |
| Ascorbyl palmitate | 38 | 63, 56 | 833, 779 | 1058, 1037.5 | 0.18, 0.92 | 0.18, 0.15 |
| Celastrol | 8 | 63, 56 | 915, 853 | 1189, 1038 | 0.11, 0.77 | 0.27, 0.15 |
| Enzastaurin | 75 | 63, 56 | 792, 749 | 1120, 1055 | 0.85, 0.68 | 1, 0.78 |
| KU-0063794 | 10 | 63, 56 | 855, 806 | 1122, 1100 | 0.61, 0.47 | 0.59, 0.39 |
| ML-228 | 6 | 63, 56 | 873, 854 | 1110, 1081.5 | 0.46, 0.60 | 0.79, 0.023 |
| Rilmenidine | 10 | 63, 56 | 888, 834 | 1104, 1087 | 0.77, 0.43 | 0.43, 0.15 |
| RO4987655 | 8 | 63, 56 | 634, 843 | 1106, 1162 | 0.21, 0.11 | 0.39, 0.012 |
| Selumetinib, Celastrol | 100, 8 | 60, 56 | 861, 853 | 1182, 1152.5 | 0.78, 0.18 | 1, 0.0026 |
| Control | - | 129, 112 | 872, 813 | 1145.5, 1012 | - | - |

## RESULTS

### Study design

We initially utilized the Connectivity Map (CMAP) database^20^ to profile the effects of over 4,000 different compounds on cellular gene expression using longevity signatures^10^. We then selected 111 top-ranking compounds (i.e. based on aggregate positive association with longevity signatures) for follow-up studies. We measured their effects on gene expression in primary human hepatocytes using the L1000 platform^20^ and again applied our longevity signatures to select compounds for further study in mice. In addition, when selecting compounds for *in vivo* study, we prioritized compounds with minimal effects on cell viability in primary human hepatocytes, and compounds for which there were published dosages for oral or dietary administration in mice^10^.

Building on our previous study^10^, we administered a combined total of 45 different dietary interventions to 3-month-old male UM-HET3 mice for 1 month and performed bulk mRNA-seq on liver and kidney tissues. We then performed gene set enrichment analysis (GSEA)-based testing of compound-induced gene expression changes against signatures of established lifespan-extending interventions^9^ and signatures observed in naturally long-lived mammalian species across tissues^8^. For these analyses, we utilized pooled mRNA-seq data as we have previously shown that gene expression changes induced by interventions are highly correlated across liver and kidney tissues^10^. Finally, we ranked the forty-five tested interventions based on their association with four intervention signatures (growth hormone (GH) deficiency, caloric restriction (CR), median lifespan, and maximum lifespan) and three naturally long-lived mammalian species signatures (brain, kidney, and liver) by taking an equally weighted average across all signatures for each intervention (**Fig. 1**).

**Figure 1:**
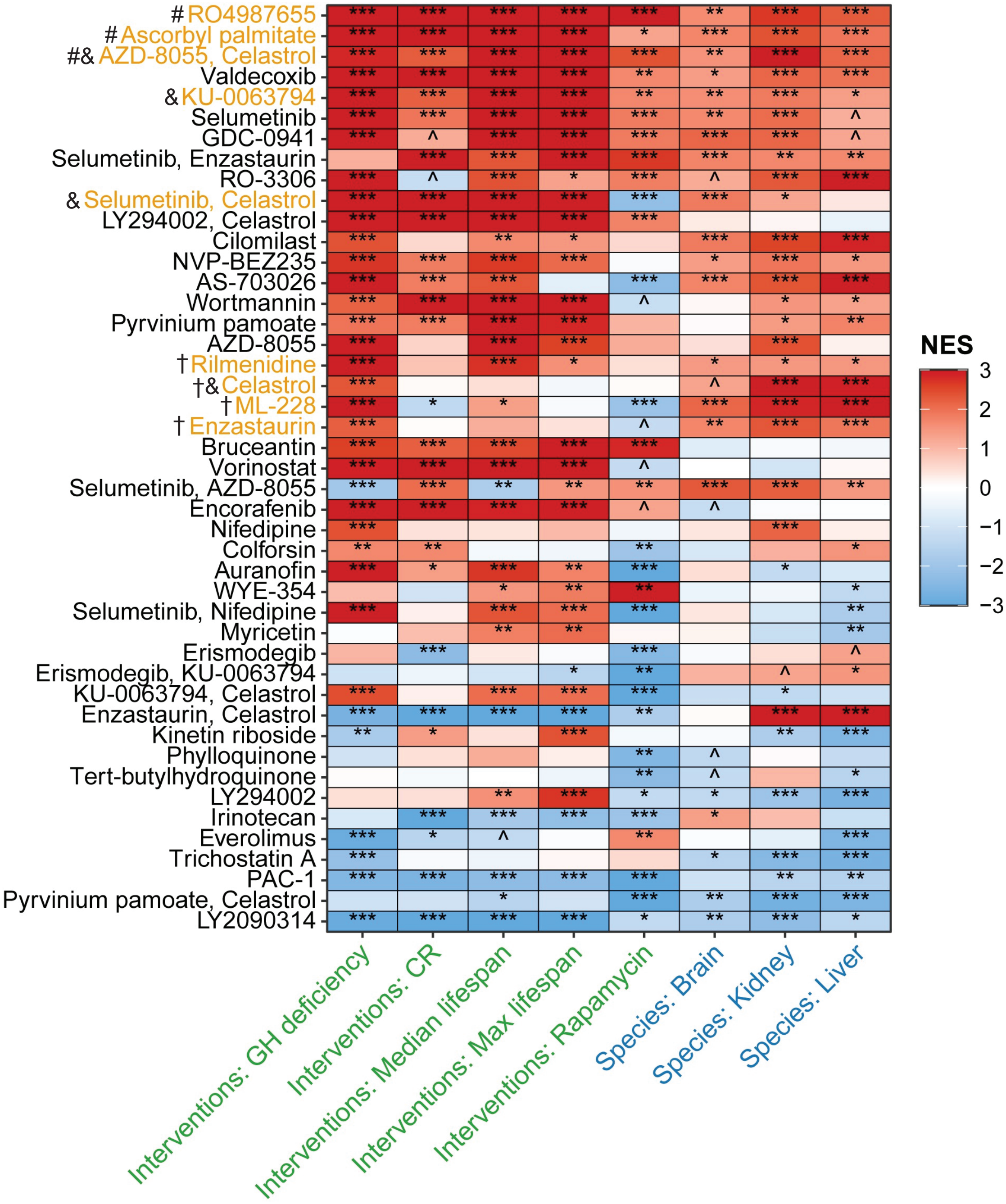
Associations of gene expression changes induced by interventions in 4-month-old UM-HET3 males with transcriptomic signatures of longevity. Ranked aggregate associations of gene expression changes in kidneys and livers (pooled) induced by 45 different dietary interventions with signatures of lifespan-increasing interventions and signatures associated with median and maximum lifespan extension in mice (green), and transcriptomic signatures of naturally long-lived mammalian species (blue). NES: normalized enrichment score. ^adjusted p-value < 0.1, *adjusted p-value < 0.05, **adjusted p-value < 0.01, ***adjusted p-value < 0.001. P-values were corrected for multiple comparisons using the Benjamini-Hochberg method. Compounds selected for lifespan experiments in UM-HET3 mice are shown in orange. #: selected for lifespan studies based on aggregate positive association with longevity signatures, †: selected for lifespan studies based on aggregate positive association only with transcriptomic signatures of naturally long-lived mammalian species, &: selected for lifespan studies based on aggregate positive association with longevity signatures and previous data showing lifespan extension in C57BL/6JN mice.

### In silico and in vitro methods predict interventions that induce pro-longevity changes to gene expression in mouse tissues

We found that the majority of the tested interventions induced significant changes in tissue gene expression that were positively associated with the transcriptomic signatures. In particular, RO4987655, ascorbyl palmitate, and AZD-8055 + celastrol showed the most significant positive associations across all signatures. We did not choose valdecoxib or GDC-0941 for follow-up study because neither of these two compounds extended the lifespan of aged C57BL/6JN mice in our previous study; moreover, GDC-0941 also failed to extend lifespan in UM-HET3 mice^10^. In contrast, compounds such as rilmenidine, celastrol, ML-228, and enzastaurin showed weak associations with several intervention signatures but consistent positive associations with signatures of naturally long-lived mammalian species, suggesting that they may increase mammalian longevity via mechanisms that are not well-represented in current intervention data. Finally, KU-0063794 and selumetinib + celastrol demonstrated strong positive associations with most signatures, and in our previous studies^8,10^, we had observed that KU-0063794, selumetinib, and celastrol each significantly extended the lifespan of aged C57BL/6JN mice, either in males or in data pooled across sexes. Therefore, we prioritized these interventions for follow-up testing to see if their pro-longevity effects may be strain-independent (KU-0063794), and to determine if compounds with different pro-longevity mechanisms (celastrol and selumetinib, AZD-8055 and celastrol) may show additive effects on mouse lifespan when co-administered.

### Long-term AZD-8055 and celastrol treatment extends lifespan in UM-HET3 females

To this end, we undertook lifespan experiments in UM-HET3 mice following the protocols of the ITP to evaluate whether drugs or combinations selected through gene expression signatures may extend mouse lifespan. Based on the selection criteria described above, we selected nine interventions at the same doses used previously: ascorbyl palmitate (38 ppm), selumetinib (100 ppm) + celastrol (8 ppm), KU-0063794 (10 ppm), celastrol (8 ppm), rilmenidine (10 ppm), ML-228 (6 ppm), RO4987655 (8 ppm), enzastaurin (75 ppm), and AZD-8055 (20 ppm) + celastrol (8 ppm). We administered these interventions in rodent diets starting at 6 months of age and continued treatment for the remainder of their lifespans. Statistics summarizing the results of these experiments are listed in **Table 1**. One deviation from the ITP protocol was that all mice in the cross-sectional group (i.e., a subset of mice sacrificed at 22 months of age for tissue harvest) were included in one version of the survival analysis, including the summary statistics shown in **Table 1**.

For female mice treated with AZD-8055 + celastrol (**Fig. 2A,B**), there was a significant survival benefit (p = 0.0191, log-rank test not adjusted for multiple comparisons). However, if cross-sectional mice are omitted from survival analysis, as is typical of ITP studies, the p-value for this comparison increases to 0.058. Median survival increased by 10.7% from 813 days to 900 days. Moreover, the age of the 90^th^ percentile also increased by 10.5% from 1012 days to 1118 days. The Wang-Allison test, which compares the number of live mice in control and treated groups at the 90^th^ percentile of their joint survival table, also indicated beneficial effects of AZD-8055 plus celastrol on this measure of extreme longevity in females (p = 0.0013, not adjusted for multiple comparisons). While no other tested intervention significantly extended median lifespan of females, selumetinib + celastrol, RO4987655, and ML-228 all significantly extended maximum lifespan (p = 0.0026, 0.0115, and 0.0228 respectively, not adjusted for multiple comparisons). In contrast, for male mice, no intervention demonstrated a statistically significant effect on median or maximum lifespan.

**Figure 2:**
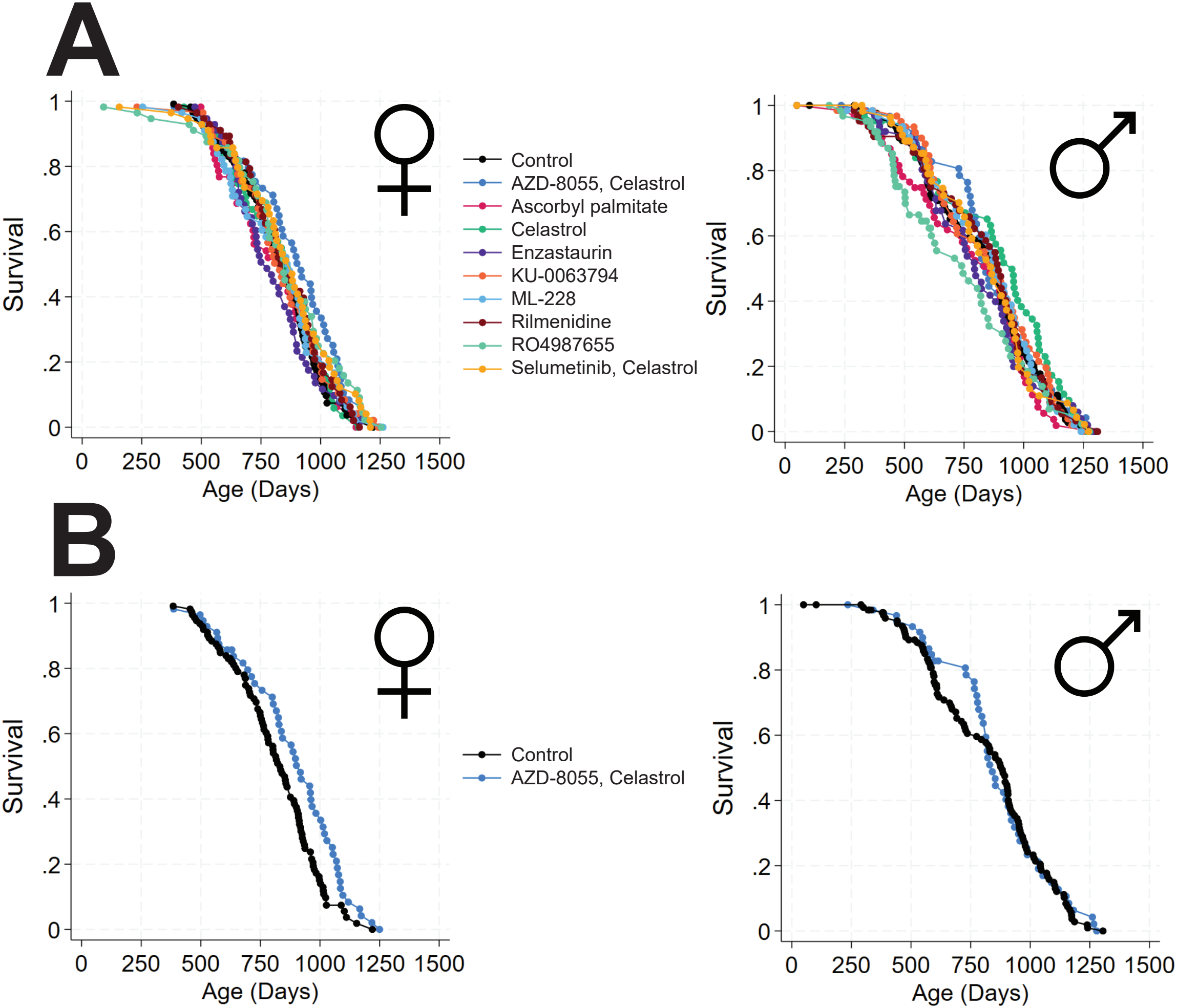
Survival curves for top-ranking interventions predicted to extend mouse lifespan. A. Survival curves for all tested interventions separated by sex (females: left, males: right). B. Survival curves for AZD-8055 + celastrol and control separated by sex (females: left, males: right). Summary statistics for lifespan experiments are listed in **Table 1**. P-values for effects on median and maximum (90th percentile) were determined by log-rank and Wang-Allison tests, respectively, and were not corrected for multiple comparisons.

To verify that the correct interventions were successfully incorporated into the rodent diets, we assessed drug concentration in a single batch of diets by LC-MS (**Table 2**). We constructed standard curves for each compound by titrating drug into control diet matrix and fitting the data with non-linear least-squares regressions. Using this approach, we measured the average drug concentration (expressed as parts per million (ppm) i.e. mg of drug per kg of diet) for each compound, except ascorbyl palmitate, in 3 separate pellets. Except for ascorbyl palmitate, which was unstable in control diet matrix, all compounds were successfully detected and their concentrations were determined. Average drug concentrations were consistent across different pellets, although many drugs were detected at levels significantly lower (< 50%) than their expected concentrations, including celastrol, rilmenidine phosphate, and ML-228.

**Table 2.** Summary statistics of lifespan results. Measured drug concentrations in diets

| Compound(s) | Nominal Concentration(s) (ppm) | Measured Concentrations (ppm) | Standard Deviations (ppm) | Percent of Expected (%) |
|---|---|---|---|---|
| AZD-8055, Celastrol | 20, 8 | 15.5, 1.0 | 3.4, 0.2 | 77.5, 12.5 |
| Celastrol | 8 | 1.4 | 0.03 | 17.5 |
| Enzastaurin | 75 | 63.3 | 0.1 | 84.4 |
| KU-0063794 | 10 | 11.9 | 0.01 | 119 |
| ML-228 | 6 | 2.6 | 0.1 | 43.3 |
| Rilmenidine | 10 | 4.5 | 0.04 | 45 |
| RO4987655 | 8 | 5.8 | 0.08 | 72.5 |
| Selumetinib, Celastrol | 100, 8 | 85.8, 0.9 | 0.2, 0.03 | 85.8, 11.3 |

### Long-term treatments do not show robust pro-longevity changes in liver gene expression

To evaluate the effects of the treatments on gene expression following long-term treatment, we sacrificed a subset of mice at ∼22 months of age from the lifespan studies and performed mRNA-seq on their livers (**Fig. 3**). By principal component analysis (**Fig. 3A**), we observed separation by sex along principal component 1, as well as separation of KU-0063794-treated livers in females along principal component 2, along with a couple of female outliers. After removal of these PCA outliers, we performed differential expression analysis separately for both sexes and obtained differentially expressed genes (adjusted p-value < 0.05) only for roughly half of the treatment groups (**Fig. 3B**). We then utilized gene set variation analysis to determine affected molecular pathways using Hallmark, Reactome, and KEGG ontologies (**Fig. 3C**). For males, following correction for multiple comparisons, KU-0063794, ML-228, and AZD-8055 + celastrol all led to significant downregulation of mitochondrial translation and oxidative phosphorylation, whereas several of the other treatments caused an upregulation of genes involved in innate immunity. In particular, strong upregulation of the complement cascade following long-term treatment with RO4987655 could partially explain the decreased survival at early ages for males treated with this drug, even though the effects on median lifespan were not statistically significant. For females, in contrast, only cell cycle genes were downregulated by multiple treatments, which may be artifactual based on individual comparisons to a single control group.

**Figure 3:**
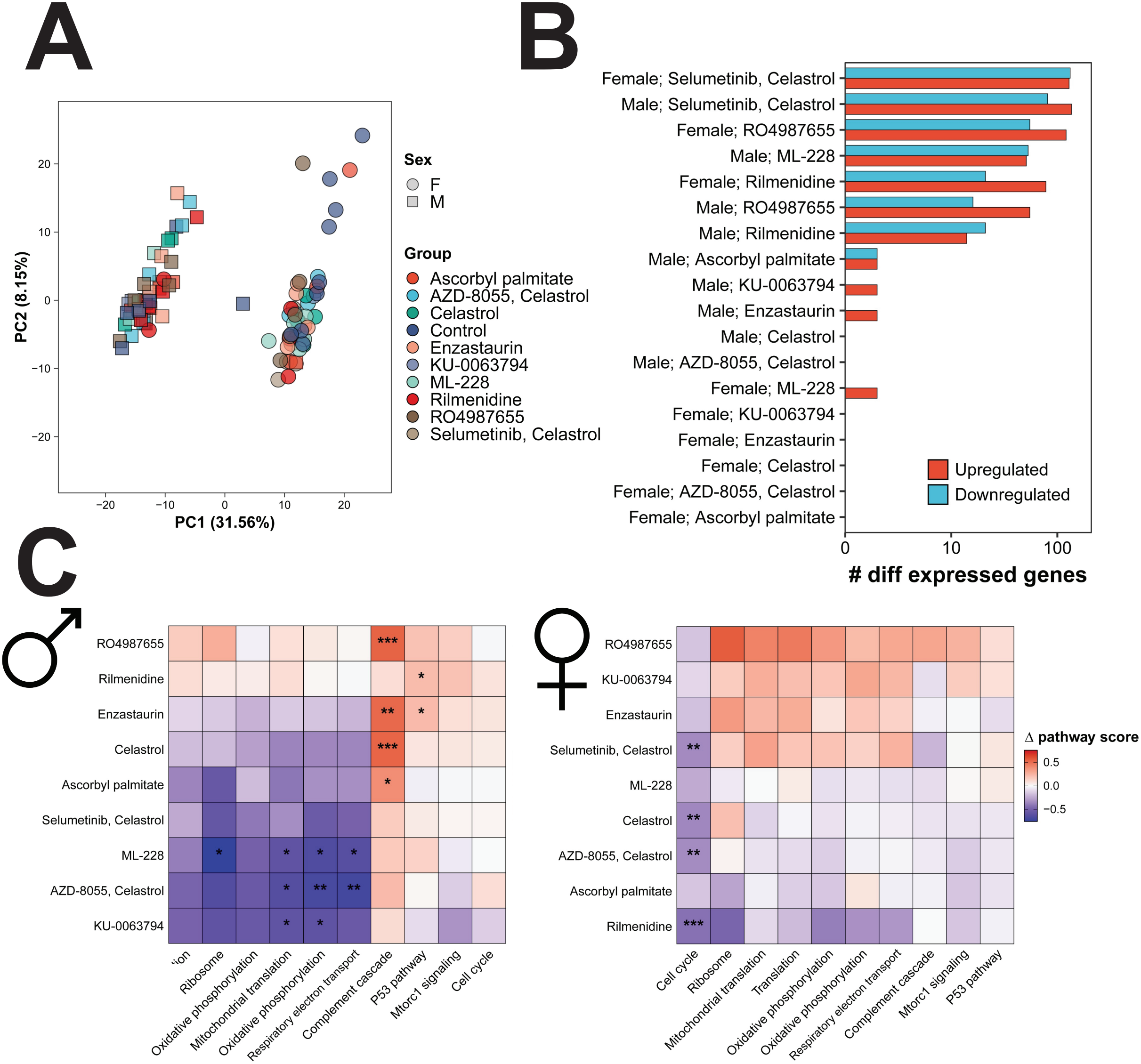
Effects of interventions tested in lifespan studies on liver gene expression in 22-month-old UM-HET3 mice. A. Principal component analysis of normalized mRNA-seq data. B. Results of differential expression analysis. C. Gene set variation analysis (GSVA) of gene expression changes in the livers of 22-month-old male UM-HET3 mice induced by interventions. Score Δ: treatment minus control differences in GSVA scores. *adjusted p-value < 0.05, **adjusted p-value < 0.01, ***adjusted p-value < 0.001. P-values were corrected for multiple comparisons using Dunnett’s correction. n = 3-9 per group

Finally, we again performed a signatures-level analysis to see if the compounds chosen for the lifespan studies elicited the same pro-longevity changes in gene expression following long-term treatment as they did with short-term treatment (**Fig. 4A**). However, no treatments in either sex, apart from RO4987655 in females, showed significant positive association with any of the interventions or species signatures. In fact, in males, both selumetinib + celastrol and ML-228 showed only significant negative association with the intervention signatures. Thus, the gene expression changes induced by the compounds in 4-month-old UM-HET3 mice after 1 month of treatment were not recapitulated following long-term treatment in 22-month-old UM-HET3 mice in this assay. Consistently, signature matching analysis across these two age groups in males did not identify corresponding short- and long-term interventions significantly better than chance, providing no statistically significant evidence that intervention-specific transcriptomic signatures were preserved across the two experimental conditions (**Fig. 4B**). Moreover, although the combination of AZD-8055 and celastrol extended lifespan in female UM-HET3, it did not produce statistically significant transcriptomic effects as assessed by GSVA and gene signature analysis in old mice following long-term treatment.

**Figure 4:**
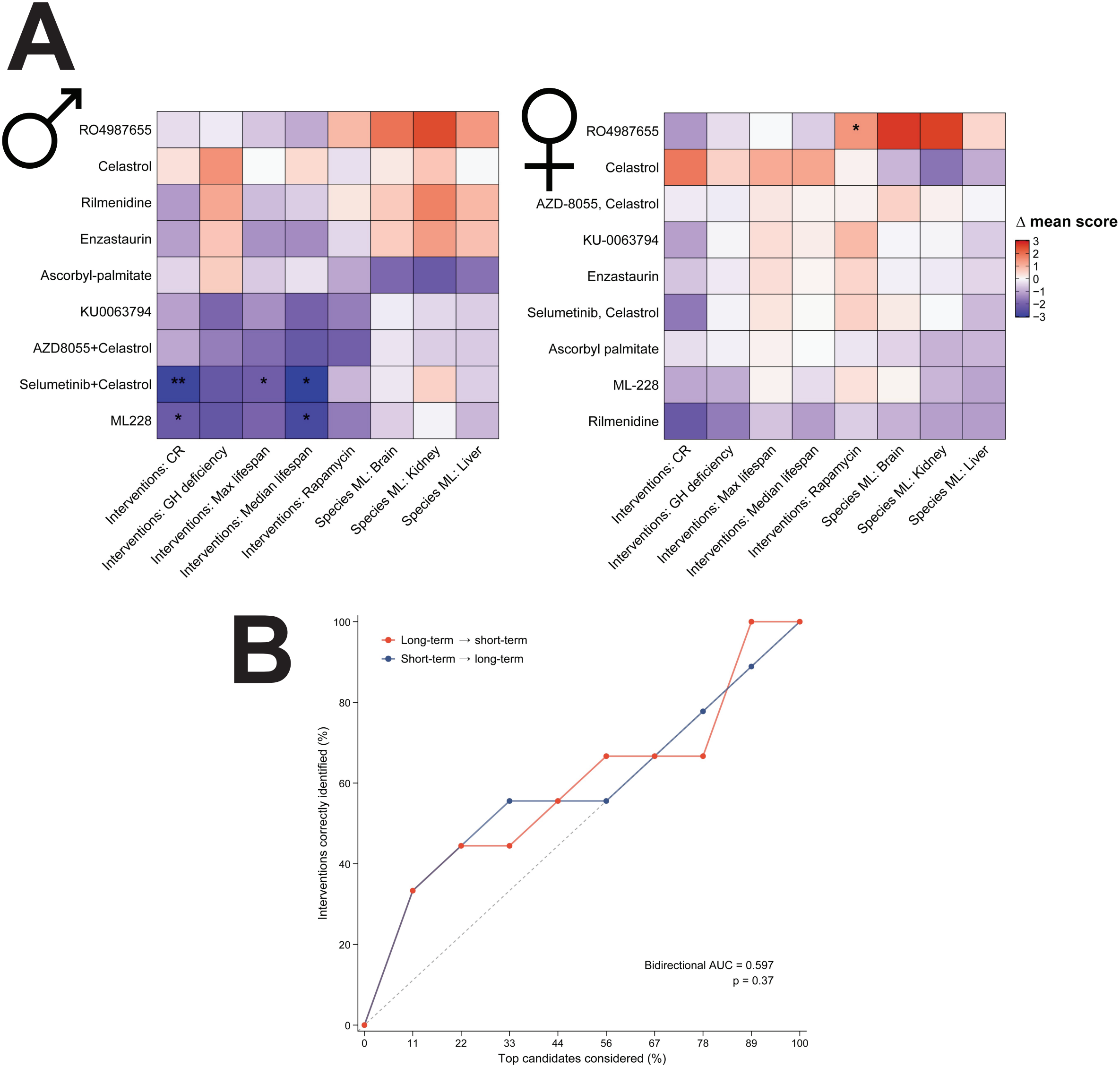
Associations of gene expression changes induced by interventions tested in lifespan studies in old UM-HET3 mice with transcriptomic signatures of longevity. A. Associations of gene expression changes in the livers of 22-month-old UM-HET3 mice (split by sex) induced by interventions with signatures of lifespan-increasing interventions and signatures associated with median and maximum lifespan extension (“Interventions”), and transcriptomic signatures of naturally long-lived mammalian species (“Species ML”). Δ mean score: treatment minus control differences in enrichment scores. *adjusted p-value < 0.05, **adjusted p-value < 0.01. P-values were corrected for multiple comparisons using Dunnett’s correction. n = 3-9 per group. B. Matching of short-term and long-term transcriptomic signatures of interventions in males. Curve shows the percentage of the 9 interventions selected for the longevity study correctly identified within the top-ranked candidates, expressed as percentage of all candidates. Candidates were ranked by Spearman correlations between short- and long-term differential expression signatures. Colors indicate matching direction, and the dashed line reflects chance performance. The retrieval AUC is averaged across treatments and directions, with significance assessed using a two-sided permutation test with 10,000 permutations.

## DISCUSSION

We used molecular biomarkers of longevity to prioritize interventions with the potential to extend mammalian lifespan based on their ability to induce specific gene expression changes following short-term treatment in UM-HET3 mice. To this end, we utilized gene expression signatures of lifespan-extending interventions and exceptionally long-lived mammalian species^8,9^ to identify compounds for lifespan testing. While we previously reported that four of ten compounds selected using this approach significantly increased median lifespan in C57BL/6JN male mice, one of ten compounds increased lifespan when both sexes were combined, and two of three extended lifespan in UM-HET3 mice^10^, here only one (AZD-8055 + celastrol) of the nine interventions tested significantly extended lifespan in UM-HET3 mice of either sex. These differences across experimental settings underscore the context dependence of intervention effects and the importance of validating predicted geroprotective compounds in more than one stock and in more than one laboratory, particularly when the initially observed effects on median lifespan are modest (∼10%). For example, one intervention (KU-0063794) which we previously reported to extend lifespan in old C57BL/6JN mice did not extend lifespan in UM-HET3 mice in this study. At the same time, the identification of a novel lifespan-extending combination in UM-HET3 mice supports the potential utility of transcriptomic longevity signatures for prioritizing candidate interventions, while suggesting that their predictive value may be further improved by integrating additional molecular and experimental information.

Interpretation of our survival results is complicated because the female UM-HET3 mice in this study were shorter-lived than females in previous ITP studies at the UM site. Control females in our study had a median survival of 813 days, which was 70 days lower than the UM average for ITP control females of 883 days^21^. In comparison, control males in our study had a median survival of 872 days, which was slightly above the UM mean for ITP male controls of 852 days. Thus, repeat studies are necessary to confirm if AZD-8055 and celastrol treatment extends median and maximum lifespan in female or male UM-HET3 mice. A second complication comes from whether to include the truncated survival values for mice euthanized at 22 months of age for tissue harvest. The ITP standard analysis does not include such mice, and if we had followed this precedent, the p-value for AZD-8055 + celastrol would have been 0.058 (without adjustment for multiple comparisons). Including the mice designated for mid-life euthanasia produces p = 0.0191, but the decision to include the animals euthanized at 22 months of age gives higher weight to deaths that occur prior to 22 months of age. Moreover, comparisons between ITP studies and the survival data presented here are further complicated by differences in statistical power. ITP survival studies typically involve approximately 150 mice of each sex for each treatment group and 300 control mice of each sex. The present study used approximately one-third as many mice (50 per sex per treatment and 100 controls of each sex) and thus had substantially lower statistical power than a typical ITP experiment, while our previous studies^8,10^ had even smaller sample sizes. Smaller studies may fail to detect modest lifespan benefits and may yield less precise estimates of treatment effects, further limiting comparisons between the approaches. Finally, for future lifespan studies, it may be important to optimize the dosages of AZD-8055 and celastrol. Doses for these compounds were selected based on previous studies in rodents^10^.

In contrast to rapamycin, which specifically binds FKBP12 and inhibits the mTORC1 complex^22^, AZD-8055 is a competitive, dual inhibitor of mTORC1 and mTORC2 that binds to the ATP binding site of mTOR kinase^23^. Inhibition of mTORC1 alone is thought to be associated with longevity, whereas inhibition of mTORC2 may be deleterious and impair glucose tolerance^24,25^. To this point, long-term rapamycin treatment can result in indirect disruption of mTORC2 and lead to reduced glucose tolerance, especially in males^26,27^. It is thus thought that the negative consequences of mTORC2 inhibition may be sex-specific to males^28^. In this light, it is possible that AZD-8055 treatment led to an extension in median lifespan in females only, which was approximately half the increase previously observed in female mice treated with rapamycin^4,29,30^, due to deleterious inhibition of mTORC2. However, an interaction with celastrol cannot be ruled out since we did not test AZD-8055 on its own.

Celastrol is a pentacyclic triterpenoid derived from the roots of *Tripterygium wilfordii* that has demonstrated broad anti-inflammatory, anti-oxidant, anti-cancer, and anti-bacterial properties^31–33^. While celastrol lacks a clear mechanistic target, it is thought to act by suppressing NF-κB signaling, upregulating apoptosis and heat shock protein activity, and reducing proteasomal activity^34,35^. In previous studies, celastrol treatment has been shown to increase lifespan in *C. elegans*, *Drosophila melanogaster*, and transgenic mouse models of amyotrophic lateral sclerosis^36–38^. Furthermore, AZD-8055 can also extend lifespan in *Drosophila melanogaster*, as well as mitigate cellular phenotypes associated with fibroblast replicative senescence such as increased granularity and vacuolization^39–41^. In our previous study^10^, we found that AZD-8055 administered to 20-month-old C57BL/6JN mice specifically extended the lifespans of males, whereas celastrol extended lifespan only when males and females were combined. However, the increases in median lifespan were modest (less than 10 percent), and sample sizes were considerably smaller than in our current study. Moreover, an inbred mouse strain was used, which may exhibit strain-specific positive or negative effects.

AZD-8055 has been in clinical development for treating glioblastomas and other cancers^42–44^, but did not progress beyond Phase I/II testing due to hepatotoxicity^45,46^, and its development program was thereafter discontinued by AstraZeneca. Celastrol, on the other hand, has been shown to suppress microglial activation and neuroinflammation^47^, suppress learning and memory deficits in murine models of Alzheimer’s disease and diabetes^48,49^, and attenuate the loss of dopaminergic neurons in rodent and *Drosophila* models of Parkinson’s disease^50–52^. Celastrol has also been under clinical investigation as a chemotherapeutic, but its development was hampered by its poor water solubility and narrow therapeutic window^31–33^.

One goal of this study, and of the prior study using both C57BL/6JN and UM-HET3 mice^10^, was to determine whether selecting drugs or drug combinations based on longevity-associated mRNA expression patterns, either alone or in combination with other pertinent information, could facilitate the systematic molecularly guided identification of lifespan-extending interventions. It is therefore of interest to compare the outcomes of this approach with those of the ITP drug selection procedures, which involve expert review of proposals based on professional judgement, mechanistic hypotheses, and preliminary experimental data, typically without systematic RNA-seq-based screening. Of the 66 different agents tested by the ITP to date, 14 (21%) have produced a significant lifespan extension in male UM-HET3 mice, and 4 (6%) have produced a significant effect in females. This tabulation counts two drugs, rapamycin and acarbose, as successful in both sexes. Of the 16 drugs (or drug pairs) tested in this and the previous studies^8,10^, 5 (31%) produced a significant result in males, and 1 (6%) (AZD-8055 + celastrol, this paper) produced a significant result in females, even though only males were used to screen the drugs for their longevity-associated effects on gene expression. The observed success rate in males, 5/16 (31%), using mRNA data as a major criterion for drug selection, is not significantly different from that observed in the ITP dataset (14/66; p = 0.51). Similarly, no significant difference was detected in females (1/16 in the RNA-guided selection vs 4/66 for the ITP procedure; p = 0.99)., These comparisons should be interpreted cautiously, as the two approaches differ substantially in candidate selection, statistical power, and experimental design. Most lifespan experiments in the RNA-guided studies, including those yielding both positive and negative results, were conducted in single-site cohorts that were much smaller than those typically used by the ITP. Furthermore, the previous study primarily evaluated lifespan effects in aged C57BL/6JN mice, whereas the current study used UM-HET3 mice with treatment initiated at six months. These differences in statistical power, genetic background, treatment initiation age, and experimental conditions complicate the interpretation of the observed success rates. Importantly, transcriptomics-guided screening and conventional hypothesis-driven drug selection rely on different, complementary sources of evidence. While the latter is largely guided by existing mechanistic knowledge and preliminary experimental findings, transcriptomics-based screening enables systematic prioritization of compounds based on their molecular effects, without requiring prior knowledge of their mechanisms or potential effects on longevity. Thus, these approaches should be viewed as complementary, not competing, strategies that might in principal be integrated to facilitate the identification of candidate geroprotectors. Inclusion of data based on proteomic and/or metabolomic changes might also provide additional advantages in deciding which drugs deserve highest priority for full-scale lifespan studies^53–55^.

It is also worth noting that four of the drugs documented to increase survival in males in the RNA-based selection studies were later tested in a second mouse cohort; one of these four (25%; selumetinib in males) produced a significant lifespan benefit there. Of the 7 ITP drugs tested in replication studies so far, 4 (57%) produced a significant benefit in the second test population. For drugs that produced lifespan benefits in females, 2/2 (100%) yielded significant effects in the second ITP study. These small numbers, together with differences in experimental conditions and statistical power, limit conclusions about the relative reproducibility of the two approaches. The ITP has initiated a test of AZD-8055 + celastrol in both sexes, at the doses used in our study, in the C2026 ITP cohort. It will be of great interest to determine whether the lifespan extension observed in female UM-HET3 mice can be replicated across the three ITP laboratories.

Beyond the comparison with the ITP, our previous^10^ and current studies revealed several important features of intervention-induced transcriptional responses that may inform future screening strategies for identifying interventions that extend mammalian lifespan. We have found that many tested interventions induce similar effects on gene expression in different tissues, suggesting that profiling fewer representative tissues may be sufficient for initial assessment of intervention effects. Furthermore, we have found that gene expression changes induced by interventions *in vitro* are substantially different from those induced in the tissue from which the *in vitro* cultured cells are derived^10^. Therefore, it may be advisable to prioritize *in vivo* treatments in order to better predict the effects of different interventions on mammalian healthspan and lifespan. Interestingly, we observed distinct effects of the interventions on gene expression depending on treatment duration in UM-HET3 mice, as well as differences between males and females. The lack of significant positive association between short-term and long-term effects of the same compounds suggests that molecular changes after brief treatment may not consistently reflect the effects of sustained exposure. Tests of mRNA levels after long-term exposure may reflect a mixture of direct drug effects, [drug x age] interactions such as retardation of age changes, and compensatory changes in gene expression in response to the primary drug effects. These findings highlight treatment duration and sex as important variables in transcriptomics-based intervention screening and suggest that longitudinal molecular profiling may improve the identification of candidates with significant biological effects.

Our findings also highlight several limitations of the current screening approach and suggest opportunities for improving transcriptomics-guided discovery of lifespan-extending interventions. Many interventions in the current study induced relatively few differentially expressed genes during short-term screening, and several compounds were selected despite weak or inconsistent longevity-associated transcriptional responses. Furthermore, the short treatment duration used during screening may have limited the correspondence between the observed molecular responses and the longevity-associated signatures, which were largely derived from long-term interventions. Together, these limitations may restrict our ability to fully evaluate the predictive potential of the screening when candidates are selected based on stronger and more consistent molecular evidence. Future improvements, including assessment of longer-term drug effects on gene expression, expansion of the compound panel evaluated in mouse tissues to identify candidates with stronger molecular responses, incorporation of complementary validated quantitative transcriptomic biomarkers^56^, and evaluation of dose- and sex-specific effects may improve the predictive performance of this approach. Integration of gene expression data with additional molecular modalities, such as proteomic or metabolomic signatures of lifespan-extending interventions^53,54^, may further improve identification of effective interventions beyond what can be achieved using transcriptomic data lone. Further studies may help optimize experimental conditions and refine molecular biomarker-guided strategies for identifying novel lifespan-extending interventions.

## ACKNOWLEDGEMENTS

We would like to thank the animal care team at the University of Michigan: Jacob Sheets, Lori Roberts, Micah Bush, Robert Dilg, and Lindsey Burger.

## DATA AVAILABILITY STATEMENT

All supporting data are available as supplemental data files and/or upon request from the corresponding author.

